# 3-photon intravital imaging to quantify tubule length and glomerular function in the kidney of live animals

**DOI:** 10.64898/2026.12.18.772568

**Authors:** Pieter A. Leermakers, Sem Tuerlings, Gert-Jan Bakker, Caro Bos, Georgina Gyarmati, János Peti-Peterdi, Joost G.J. Hoenderop, Peter Friedl, Jeroen H.F de Baaij

**Affiliations:** Department of Medical BioSciences, Radboud university medical center, Nijmegen, The Netherlands; Departments of Physiology and Neuroscience, and Medicine, Zilkha Neurogenetic Institute, University of Southern California, Los Angeles, USA

## Abstract

Two-photon intravital microscopy (IVM) of the kidney suffers from light scattering that limits imaging to the superficial layers of the kidney. In adult mice, tubular segments or glomeruli can therefore not be visualized completely.

Here, we introduce three-photon (3P) excitation for IVM of the kidney using an ultra-short pulse femtosecond laser in the short-wave infrared range (1300 and 1650 nm). Kidney-specific linear and non-linear laser toxicity limits were determined. 1650 nm excitation resulted in superior signal-to-background and signal-to-noise ratio over 1300 nm excitation, resulting in increased imaging depth. Glomerular and tubular structures were visualized up to 250 µm deep in the cortex. Using transgenic mice expressing tdTomato in the distal convoluted tubules (DCT), DCT length of 579±72 µm was quantified. Accuracy was confirmed by comparison to confocal imaging of optically cleared kidney *ex vivo* (519±50 µm). Lastly, AlexaFluor594/680-conjugated albumin was injected to study glomerular structures detectable up to 265 µm in depth. Laser injury-induced glomerular damage demonstrated leakage of the albumin into Bowman’s capsule.

Altogether, these results demonstrate that 3P microscopy increases the imaging depth in the kidney by >2-fold. We provide the proof-of-principle that 3P microscopy can be used for intravital study of DCT size and glomerular filtration.

## Introduction

Two-photon (2P) intravital microscopy (IVM) is the most advanced technique available to image live kidney function in living animals (1), and it can directly visualize dynamic functional changes in the kidney with subcellular resolution (2). In recent years, 2P-IVM has therefore been used to study both physiological processes, *e.g.* glomerular filtration and tubular flow, and pathological processes like acute kidney injury (3–5). However, light scattering in kidney tissue results in poor tissue penetration, limiting its application to the outermost layer of the cortex only (3, 4, 6).

Consequently, intravital studies into structures that lie deeply embedded in the kidney cortex are difficult. The most relevant example of these deep-tissue structures is the glomerulus, of which even the most superficial glomeruli already lie 120-150 µm within the cortex of 4-week old mice (7). Therefore, studies into glomerular function have traditionally been performed in rats or very young mice, that both have more superficial glomeruli (6, 8). Although these models have allowed the study of glomerular function and renal filtration up to the level of single-nephron glomerular filtration rates (9, 10), glomerular imaging is still challenging in available mouse models for adult-onset renal diseases (e.g. chronic kidney disease) or studies with long-term follow-up.

Studies in tubular function also suffer from the limited maximal imaging depth of 2P-IVM. Even the imaging of superficial segments, like the distal convoluted tubule (DCT), can be difficult if large portions of the segment need to be assessed. Murine DCT segments are ±550-700 µm in size, which, despite the convoluting nature of the tubule, extends beyond the maximal imaging depth of 2P-IVM (11). Therefore, the imaging of isolated, fixed, and optically cleared kidneys is currently the only available method to study DCT length and volume (11). However, optical clearing does not allow for 1) live measurements, 2) paired measurements, 3) combination with functional measurements, or 4) the measurement of highly temporal changes.

To overcome these problems, we propose the use of an ultra-short pulse femtosecond laser (∼50 fs) in the short-wave infrared (SWIR) range (1300 and 1650 nm) to achieve three-photon (3P) and four-photon (4P) excitation. Originally developed for brain imaging (12), 3P/4P microscopy has recently been shown to yield >2-fold increase in imaging depth in heterogenous and scattering tissues like bone and lymph node (13, 14), and dual-channel 3P-IVM has already been reported to increase imaging depth in kidney to 180 µm (15). We therefore hypothesize that characterization of multi-modal ultra-short pulse SWIR excitation non-linear microscopy will increase the imaging depth of the kidney significantly. Moreover, as high-energy non-linear microscopy results in both second and third harmonic generation (SHG/THG) signals and autofluorescence signals, this technique likely provides novel possibilities for label-free imaging of the kidney.

In this study, we aim to establish the use of 3P excitation IVM for live kidney imaging. We will determine optimal laser settings to maximally increase imaging depth, while preventing tissue damage. To show that this technique can be used to overcome two important problems in present-day renal imaging, we subsequently applied it to characterize 1) the length of complete DCT segments and 2) deep-tissue glomerular filtration in adult live mice.

## 2 Methods

### 2.1 Experimental animals and study design

The animals in this study were part of two approved protocols by the animal ethics board of the Radboud University Nijmegen (DEC 2021-0038, DEC 2023-0022) and the Dutch Central Commission for Animal Experiments (CCD, AVD10200202215927, AVD10300202317629). The experiments performed under DEC-2023-0022 were registered under preclinicaltrials.eu ID: PCTE0000697. Both wild-type C57BL/6NCrl (Charles River, Germany), and mice expressing *Slc12a3*-Cre-ERT2 (kind gift of James McCormick, Portland, USA) (16) that were backcrossed with R26R tdTomato mice (RRID:IMSR_JAX:007914, Jackson Laboratory, Bar Harbor, USA) (17) (*Slc12a3*-Cre-ERT2/tdTom) (subsequently referred to as DCT-tdTom) were used. Because *Slc12a3* is exclusively expressed in the DCT, the expression of tdTomato will generate a strong fluorescent signal specific to DCT cells, as validated previously (16). Wild-type mice arrived at 6-weeks of age and were acclimatized for two weeks before surgery, while DCT-tdTom mice were bred in house and maintained according to the European directive for animal experimentation (Directive 2010/63/EU), including provision of food and water *ad libitum*, 12-h light/darkness cycle, and housing at 21°C. For the DCT-tdTom mice, 5 *i.p.* injections of tamoxifen (#T5648, Sigma-Aldrich Merck, Amsterdam, The Netherlands) (75 mg/kg bodyweight) were given on successive days, followed by 1 week rest before the start of the experiments to ensure tdTomato expression. In total, 7 wild-type (2 female/5 male), 5 and DCT-tdTom (3 female/2 male) mice were used for this study.

### 2.2 Tail vein cannulation and winged abdominal imaging window (wAIW) surgery

A Neoflon Pro IV cannula (26G; #391379, Becton Dickinson, Vianen, The Netherlands) was inserted in the tail vein and backfilled with heparinized saline (0.1 ml heparin [5,000 IU/ml; #074227, LEO Pharma, Ballerup, Denmark] in 10 ml of sterile saline). Subsequently, surgical implantation of the wAIW was performed as described earlier (18–21). In short, animals were anesthetized and kept under 1.5-2% (v/v) isoflurane (Isoflutek 1000 mg/g; #QN01AB06, Alivira, Leuven, Belgium) anesthesia. Analgesia was provided 30 min prior to surgery by 0.01 mg/kg *s.c.* injection of buprenorphine (#QN02QE01, VetViva Richter GmbH, Wels, Austria). A small incision was made in the skin and muscle layer on the back of the animal over the location of the left kidney. The kidney was exposed and gently glued on a coverslip mounted in a titanium imaging window. The imaging window was sutured in the skin, completely closing the skin around the imaging window.

### 2.3 Imaging setup

The core of the imaging setup is an upright multiphoton microscope (TrimScope II, Miltenyi Biotec, Leiden, the Netherlands) that has six ultrasensitive PMTs distributed over a two- and a four-channel port. The system is equipped with a tunable Ti:Sa 80 MHz laser (Chameleon Ultra, Coherent, CA, USA) pumping an OPO (MPX, APE, Berlin, Germany) for 1050 nm 2P excitation, and an OPA (Cronus 3P, Light Conversion, Vilnius, Lithuania) running at a pulse repetition rate of 1MHz for 1300 and 1650 nm 3P/4P excitation. The system was equipped with an 25X 1.05 NA water immersion objective (XLPLN25XWMP2, EVIDENT, Tokyo, Japan) with the back focal plane 10% overfilled. An Carpe autocorrelator with external IR sensor (APE GmbH, Berlin, Germany) and a FieldMaxII-TO power meter with PM3 sensor (Coherent) were used to monitor the pulse length and power under the objective lens. Laser pulse-length was monitored and generally ∼57 fs for 1300 nm and ∼58 fs for 1650 nm excitation for all experiments. All components were selected to facilitate wavelengths up to 1650 nm.

The setup was equipped with a warm plate (DC60 and THO 60–16, Linkam Scientific Instruments Ltd, Tadworth, UK) and a custom-made objective heater (37 °C). Scanner settings were FOV of 340×340 µm/443×443 pixel, 800 Hz, line-average 1-8, uni-directional, 2.02 µs pixel dwell time, unless otherwise indicated.

Filter settings/PMT configurations: sub-560 nm emission was split off to a two-channel port with a 560lp dichroic mirror and a 700SP laser blocker filter, while remaining emission was split off to a four-channel port with a 900lp dichroic mirror and a 900SP laser blocker filter. Blue-green emission was split by a 506lp (1050/1300 nm) or 532lp (1650 nm) dichroic mirror, bandpass filtered with **ch1:** 447/60 (1050/1300 nm; THG) or 505/40 (1650nm), and **ch2:** 525/50 (1300) or 562/40 (1650; THG), and detected by GaAsP detectors (H6780-01, H6780-20, or H7422A-40, Hamamatsu K.K., Hamamatsu city, Japan). Red emission was split by 650lp, 605lp, and 750sp dichroic mirrors, bandpass filtered with **ch3:** 572/28 (1050/1300 nm; tdTomato) or 593/40 (1650 nm; tdTomato), **ch4:** 620/60 (AlexaFluor594, tdTomato, PI, SHG), **ch5:** 675/67 (1050/1300 nm; AlexaFluor680, SHG) or 710/75 (1650 nm; AlexaFluor680), and **ch6:** 810/90 (1650 nm; SHG) and detected by GaAsP, or GaAs PMT detectors (H6780-20, H7422A-40, or H7422A-50, Hamamatsu K.K., Hamamatsu city, Japan). Filters were fabricated by Semrock (New York, NY) or Chroma Technology GmbH (Olching, Germany).

### 2.4 Intravital microscopy of the kidney

Using the imaging setup, intravital microscopy was performed using the indicated settings directly following wAIW implantation on live anesthetized mice mounted on a custom 3D printed holder by design of the Schiessl group (20) that was placed on a heating pad to maintain body temperature. Circulating volume was maintained by hourly injection of sterile 0.9% (w/v) saline (10 μl/g body weight) *i.p.*. Contrast agents to label circulating blood plasma (70kDa-Dextran conjugated with Fluorescein-5-isothiocyanate (70kDa-Dextran-FITC; #D1822, Thermo Fisher Scientific, Breda, The Netherlands), bovine serum albumin with conjugated Alexa Fluor 680 (albumin-AF680; #A34787, Thermo Fisher Scientific) or Alexa Fluor 594 (albumin-AF594; #A13101, Thermo Fisher Scientific), (10 μg/ml, 30 μl/animal)), apoptotic nuclei (propidium iodide (PI); #P4170, Sigma-Aldrich Merck (0.25 mg/ml, 10 μl/animal)), and all nuclei (Hoechst 33342; #B2261, Sigma-Aldrich Merck (4 mg/ml, 1 μl/g body weight)) were administered *i.v.* by injection via canula.

### 2.5 Non-linear and linear laser toxicity determination

Following scanner settings, FOV of 141.62×141.62 µm/281×281 pixel, 1200 Hz, line-average 5, uni-directional, 2.02 µs pixel dwell time, were used for toxicity experiments. Using 1 MHz pulse frequency, 1 mW average power under the objective corresponds to 1 nJ pulse energy. First, to study <u>short-term non-linear laser toxicity</u> effects, FOV were subjected to 5 frames continuous 1300 nm exposure with pulse energy ranging from 2.0-9.2 nJ. Pre- and post- every exposure, 5-frame images were captured with 2.0 nJ pulse energy (1300 nm), and maximum projections were generated. A line (10 pixels wide, 20 µm long) was generated over the THG-rich tubular lining of the brush border, and a profile-plot was generated of this line, for both the pre- and post-exposure image. Subsequently, PI was injected, and a 2×2 mm cortex area of 6×6 FOV (340×340 µm each) was mosaic-imaged with 10% overlap using 1300 nm, 2.0 nJ, 10 z-steps (2.5 µm step size). Exposed areas were reverse-traced using morphological features and 10-slice maximal z-projections were median filtered (1 pixel) and displayed.

To determine prolonged exposure induced <u>non-linear laser toxicity limits,</u> FOV were subjected to 3 minutes continuous 1300 nm exposure in two datasets of images with pulse energy ranging from 2.2-5.0 nJ and 1.2-2.9 nJ, and to 1650 nm exposure in two datasets of imaging with pulse energy ranging from 14-24 nJ and 9.6-20 nJ. Pre- and post-single-frame images were obtained with the lowest pulse energy tested in each respective calibration curve. The range of tested pulse energy was chosen specifically for 1300 and 1650 nm excitation based around previously reported safe non-linear toxicity limits at the sample surface in mouse dermis tumors, i.e. 2.8 nJ at 1300 nm or 8.7 nJ at 1650 nm (13). As for 1650 nm excitation, two-thirds of the excitation power is absorbed by the ∼2 mm of water between the objective and the sample, 8.7 nJ at the sample surface corresponded to 26.5 nJ under the objective (13).

Lastly, <u>linear laser toxicity limits</u> were determined. FOV were continuously exposed to pre-determined laser powers at 250 µm under the sample surface for 5 minutes. For 1300 nm excitation, average powers under the objective of 4.13-71.30 mW were used, and 10-frame pre- and post-images were generated using 2.2 mW at the superficial kidney cortex. For 1650 nm excitation, average power under the objective of 16-222 mW were used, and 10-frame pre- and post-images were generated using 14 mW at the superficial kidney cortex.

For 1650 nm excitation using 142 and 222 mW average power under the objective, experiments were repeated in a similar setting, but now with reduced average power while retaining pulse characteristics. Duty cycles (DC) were applied, where a rest period (as a factor of the imaging frame duration) was implemented after every imaging frame. Moreover, pulse-pickers (PP) were applied, in which a fold-decrease in pulse-frequency was applied. To compensate for lower pulse-frequency, line-averaging was respectively increased to standardize number of pulses per pixel.

### 2.6 Determination of local signal-to-background ratio (SBR) at the tubule border and image-wide signal-to-noise ratio (SNR)

To quantify imaging depth using 3P excitation in the kidney, z-stacks were generated for each of the three different excitation protocols described below in the DCT-tdTom animal model. For all imaging protocols, increasing power was applied in depth to keep maximal tdTomato counts in ch4 equal at all z-planes, with the max power applied equal to the maximal linear toxicity limit. As reference, stacks were obtained using 2P excitation at 1050 nm (80 MHz, 2.02 µs pixel dwell time, 8 line-average, 5-125 mW). For ultra-short pulse SWIR excitation, both 1300 nm (1 MHz, 2.02 µs pixel dwell time, 8 line-average, 2.2-71 mW), and 1650 nm (500 kHz, 2.02 µs pixel dwell time, 16 line-average, 8-71 mW) were used. A 3-pixel median filter was applied to all stacks. 10 pixel broad, 20 µm long line plots were generated perpendicular to the border of a tdTomato positive tubule with the center of the line placed on the basolateral cellular membrane every 25 µm in depth for all 6 z-stacks in every excitation wavelength.

The obtained relative gray values per trace (as percentage of max) were fitted to the following 4-parameter sigmoidal function, to determine a measurement of SBR as relative sharpness in the local tubular environment of the images (equation 1):

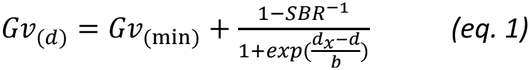

Where *Gv* represents the relative gray value at the distance *d* along the line*, Gv_(min)_* represents the percentage of background in the line-plot (*i.e.* the minimal relative gray value), SBR represents the signal-to-background ratio (*i.e.* the percentage of signal above background)*, b* represents the slope, and *d_x_* represents the distance at which the relative gray value is 50% of 1-*Gv*_(*min*)_.

SNR was determined by enhancing contrast (0.35% saturation) in all planes of the raw z-stacks (ch4). For all planes in these stacks, 15-pixel median filtering and Otsu thresholding was performed, and the result was stored as an ROI and projected on the non-filtered enhanced contrast stack. The mean gray value of the ROI was measured, a new ROI was created by dilating the first ROI by 20 pixels, and the standard deviation was measured in the inverse of this new ROI. SNR was then defined per plane as measured mean gray value divided by the standard deviation.

### 2.7 Kidney clearing and confocal imaging

After IVM experiments were performed, animals were perfused with formalin (10%, Q Path, buffered (#11699455, VWR, Amsterdam, The Netherlands)), and kidneys were harvested. Kidneys were washed three times with PBS (1 h) at room temperature (RT) with shaking, and incubated in X-Clarity polymerization initiator solution (#C13104, Aligned Genetics, Inc., Anyang, South Korea) at 4 °C (24 h). Polymerization was performed using the X-Clarity Polymerization system (Aligned Genetics, Inc., Anyang, South Korea), and samples were cleared using the X-Clarity Tissue Clearing System (Aligned Genetics, Inc., Anyang, South Korea), using 70 V, 1.4 A, 37 °C, 100 rpm pump for 20 h according to manufacturer’s protocol. Kidneys were washed in PBS (1 h), and incubated in 3% (v/v) H_2_O_2_ in PBS for 72 h with refreshing of the H_2_O_2_ every three hours during office hours. Samples were washed first in PBS 3 times (1 h), and subsequently in X-CLARITY Mounting solution (#C13101, Aligned Genetics, Inc., Anyang, South Korea) (1 h), after which they were incubated in fresh mounting solution overnight.

Samples were imaged on a Leica SP5 (Leica Microsystems B.V., Amsterdam, the Netherlands) using a HCX PLAN APO 20X 0.7NA objective, a 561 nm diode-pumped solid-state laser. For detection, a PMT was set at 571-650 nm, 700 V. Laser power was incrementally increased (AOTF) over z-depth to keep tdTomato gray-values equal. A 3×3-stack mosaic was generated (1024×1024 pixel, 436 z-slices (voxel-size 0.758×0.758×1.038 µm) and merged using the Leica LAS-AF software. The central original stack was used for quantification of DCT length.

### 2.8 Data handling, analysis, and statistics

All data handling was performed in ImageJ (Fiji) 1.54p, with some clearly indicated exceptions of data rendering for visualization purposes, that were performed with Arivis 4D (Zeiss, Jena, Germany). DCT length of both IVM imaged live kidney and confocally imaged cleared kidney was determined by loading stacks in the Fiji SNT v5.0.23 plugin (22). DCT was traced by loading the tdTomato containing channel (ch4 for IVM, ch1 for confocal) in SNT plugin and by generating a XYZ-path by manually adding points to the center of DCT in XY images going through the different z-slices. Spheroid ROI containing glomeruli were isolated from stacks before rendering in with double bandpass volume display in ARIVIS by using fit sphere option of the Fiji BoneJ plugin (23). Data handling and filtering was performed as described in figure legends, and in all cases, brightness and contrast was adjusted equally over images per figure panel only for displaying purposes.

Statistics and generation of graphs were performed in GraphPad Prism 10.6.1 (892) (GraphPad Software LLC., Boston, USA). On SBR and SNR data, 2-way ANOVA was performed with Tukey’s multiple comparisons test to test differences between excitation wavelengths. On the quantification of the DCT length, 2-tailed Welch’s student’s t-test was performed. For the glomerular damage, corrected values after damage were compared to before damage within the same glomerulus for all three depicted glomeruli using either 2-way ANOVA with Tukey’s multiple comparisons test or 2-tailed Welch’s student’s t-test, depending on if there were 2 or 3 conditions in the measured glomerulus. Significance depicted *p-*values *<0.05, **<0.01, ***<0.001, ****<0.0001.

### 2.9 AI statement

GenAI was used according to the Radboud responsible use guidelines. The Radboudumc-licensed version of copilot was used to prompt for unreported approximate calculations to help understand the data (i.e. calculation of light-cone size 0.25 mm above the focus point), and to rephrase certain sentences in the text. Gemini in Chrome was used for available knowledge searches (*e.g.* RI of different materials, availability of FIJI plugins), and both Gemini and copilot were used for the writing of short pieces of FIJI macro code. All AI generated text or code was checked by authors. No AI was used for interpretation of the data, or to write multi-sentence paragraphs of text.

## Results

### Non-linear toxicity of ultra-short pulse excitation in the live kidney

3P-excitation requires high peak pulse energy, potentially introducing unwanted phototoxicity. To determine how non-linear toxicity is handled in the live kidney, structural integrity of the kidney and blood flow were monitored during escalation of pulse energy for both 1300 and 1650 nm excitation. THG is a non-linear optical process that takes place in areas with abrupt changes in refractive indices (24), and therefore results in strong signals in, among others, the brush borders of healthy proximal tubules and the blood. We therefore tested if THG could be used as marker for loss of kidney integrity, by live assessment of the tubular lining during laser exposure and associating this to subsequent cell death (Figure S1).

SHG/THG, autofluorescence, and blood flow were monitored before, during, and after application of 250 pulses per pixel with a pre-determined pulse energy under the objective (2.0-9.2 nJ, 1300 nm) in superficial kidney tissue (Figure S1A, Movie S1). Blood flow was normal up to application of 6.7 nJ pulses, while arrested blood cells were visible using pulses of 7.6 nJ and higher (Movie S1). No alterations in tissue integrity were detected by SHG/THG/autofluorescence post-exposure using pulses up to 6.0 nJ, as can be appreciated by the overlapping profile plots of the pre- and post-exposure quantification of the brush border (Figure S1A-B, Movie S1). Application of 6.7 nJ pulses resulted in the loss of the high-intensity peak of THG signal (*i.e.* broadening it to both sides) in the brush border of the proximal tubule, a slight decrease in autofluorescence, and slight tubular constriction, of which the autofluorescence and tubular constriction recovered directly after exposure (Figure S1A, Movie S1). Application of 7.6 nJ pulses and higher resulted in brush border loss of THG signals, accompanied by clear deformations of tubular cells, massive increase in apparent cellular autofluorescence, tubular collapse, and decreased blood flow (Figure S1A-C, Movie S1).

To determine if the above-mentioned signals coincided with cell damage after 30 min, propidium iodide (PI) was injected following the exposures. Cells located in tubules exposed to pulses of 6.7 nJ showed an increase in PI signal, that was even more pronounced from 7.6 nJ and higher (Figure S1C). Combined, these data show that the decrease in THG signal at the brush border is among the earliest signals of non-linear laser toxicity.

Using the loss of THG in the brush border as marker for early damage, non-linear ultra-short pulse light toxicity limits were determined specific for the well-perfused live kidney, both for 1300 and 1650 nm excitation (Figure 1, Figure S2). To do this, FOV were exposed to 3 min of continuous scanning with a pre-defined pulse energy under the objective, to make the toxicity limits flexibly applicable within this range. With 1300 nm, no signs of non-linear toxicity during prolonged laser exposure were detectable up to and including 2.2 nJ pulses (Figure 1C, Figure S2A, Movie S2). In approximately half of the FOV exposed to 2.9 nJ pulses, some non-linear toxicity effects were detected, as evidenced by a declining THG signal in the brush border of the proximal tubule and tubule constriction (Figure S2A). All FOV exposed to >2.9 nJ pulses showed signs of non-linear toxicity, with increasing effects at higher pulse energy (Figure 1C, Movie S2). More pronounced effects include the loss of blood flow and cellular structure.

**Figure 1:**
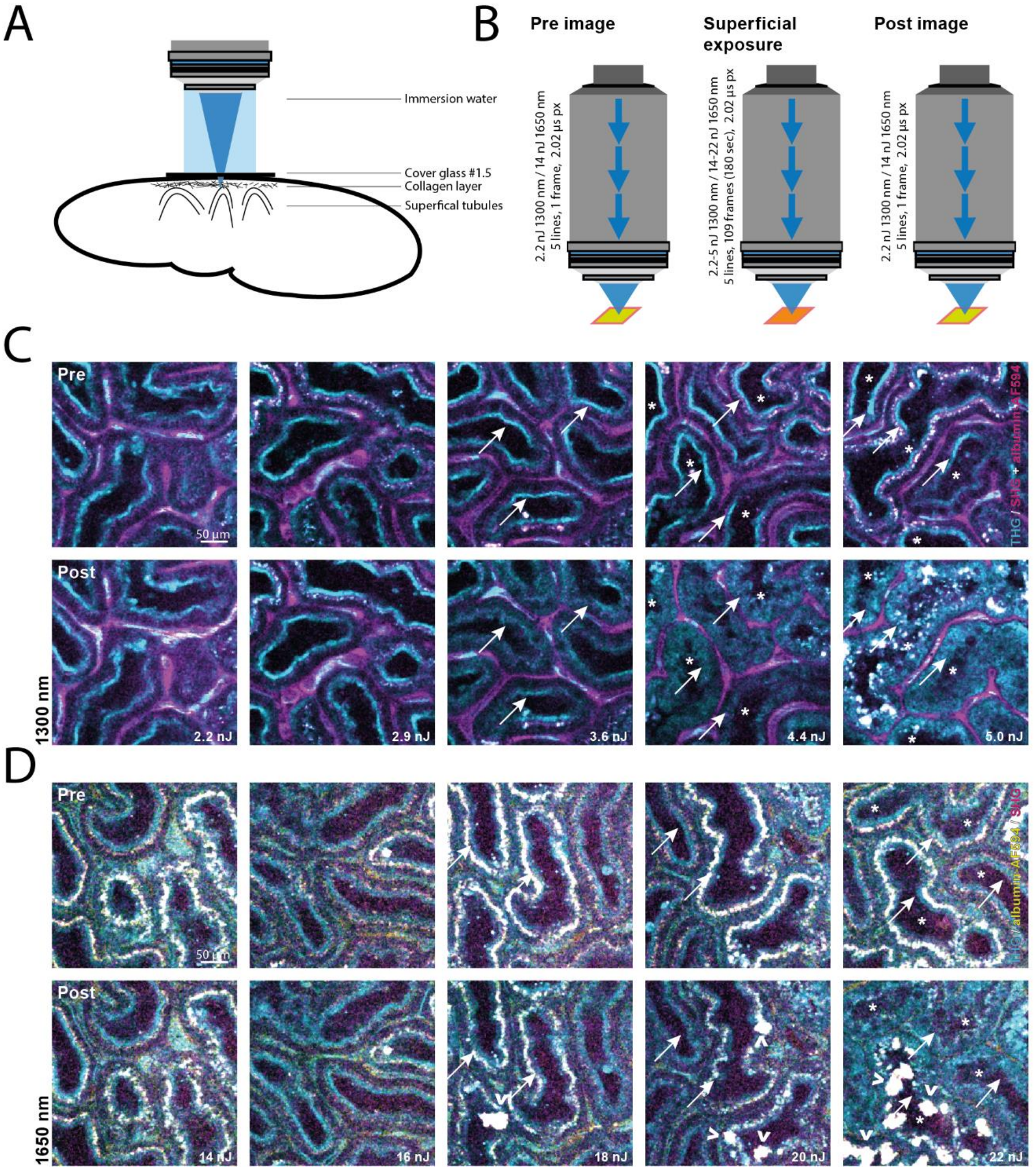
Non-linear toxicity limit calibration in the live kidney (1300/1650 nm). (A-B) FOV in the most superficial renal tubule layer were exposed to 180 sec of continuous scanning with indicated pulse energy under the objective, with single-frame images taken pre- and post- exposure. 1-pixel-median filtered pre- and post- images were depicted for **(C)** 1300 nm non-linear toxicity calibration between 2.2-5.0 nJ using 2.2 nJ for pre- and post- images, and **(D)** 1650 nm non-linear toxicity calibration between 14-22 nJ using 14 nJ for pre- and post- images. All FOV were 281*281 pixel (141.62*141.62 µm). Depicted channels are for (C) ch1 (cyan, THG), ch4 (magenta, SHG (+ albumin-AF594)), and for (D) ch2 (cyan, THG), ch4 (yellow, albumin-AF594), ch6 (magenta, SHG). Mice were i.v. injected with albumin-AF594 to monitor blood flow. ➞ indicate areas with decline in THG signal in brush border, * indicate tubules with clear morphological damage, **V** indicate expanding balloon-like structures.

With 1650 nm, no signs of non-linear toxicity during prolonged laser exposure were detectable up to and including the application of 16 nJ pulses (Figure 1D, Figure S2B, Movie S2). The first detectable toxicity effects appeared in FOV exposed to pulses with an energy of 18 nJ, which presented as clear structural damage (i.e. expanding balloon-like structures, indicative of optical breakdown and plasma formation (25, 26), with high photon counts on all detectors (ch1-ch6, data not shown)) that occurred simultaneously with declining THG signal in the brush border of the proximal tubule (Figure 1D, Figure S2B, Movie S2). As this structural damage was located in areas with high THG signal, and THG is unevenly generated by different nephron segments, different segments are not equally susceptible for non-linear damage. Indeed, using 18 nJ pulses, especially proximal tubule S2 showed signs of damage. FOV exposed to pulses of 22-24 nJ showed clear and uniform cellular destruction as observed by autofluorescence (Figure 1D, Movie S2). The above-described effects must be related to non-linear processes, as applied average power levels under the objective was at most 24 mW, which is well below previously reported limits for local heating damage in the tissue (27, 28).

### Linear toxicity of ultra-short pulse excitation in live kidney imaging

Phototoxicity may arise from linear absorption of excitation light above and below the focal plane, resulting in thermal accumulation across a larger tissue volume (27–30). Because this heating effect is proportional to the average power of the excitation beam, it can become a limiting factor for deep-tissue imaging (31–33).

To determine the potential toxicity induced by heat accumulation, we established the linear laser toxicity thresholds for prolonged imaging for both 1300 and 1650 nm excitation (Figure 2A-C). With 1300 nm excitation, continuous 5-minute deep-tissue exposure using average powers under the objective of at least 71 mW did not result in observable toxic effects at the superficial level of the kidney (Figure 2B). With 1650 nm excitation, no toxic effects were observed using a similar approach up to 68 mW (Figure 2C). Deep-tissue exposure to higher average powers of 142 and 222 mW resulted in high amounts of autofluorescence, clear cellular flattening and decreased THG at the brush border of the superficial kidney (Figure 2C).

**Figure 2:**
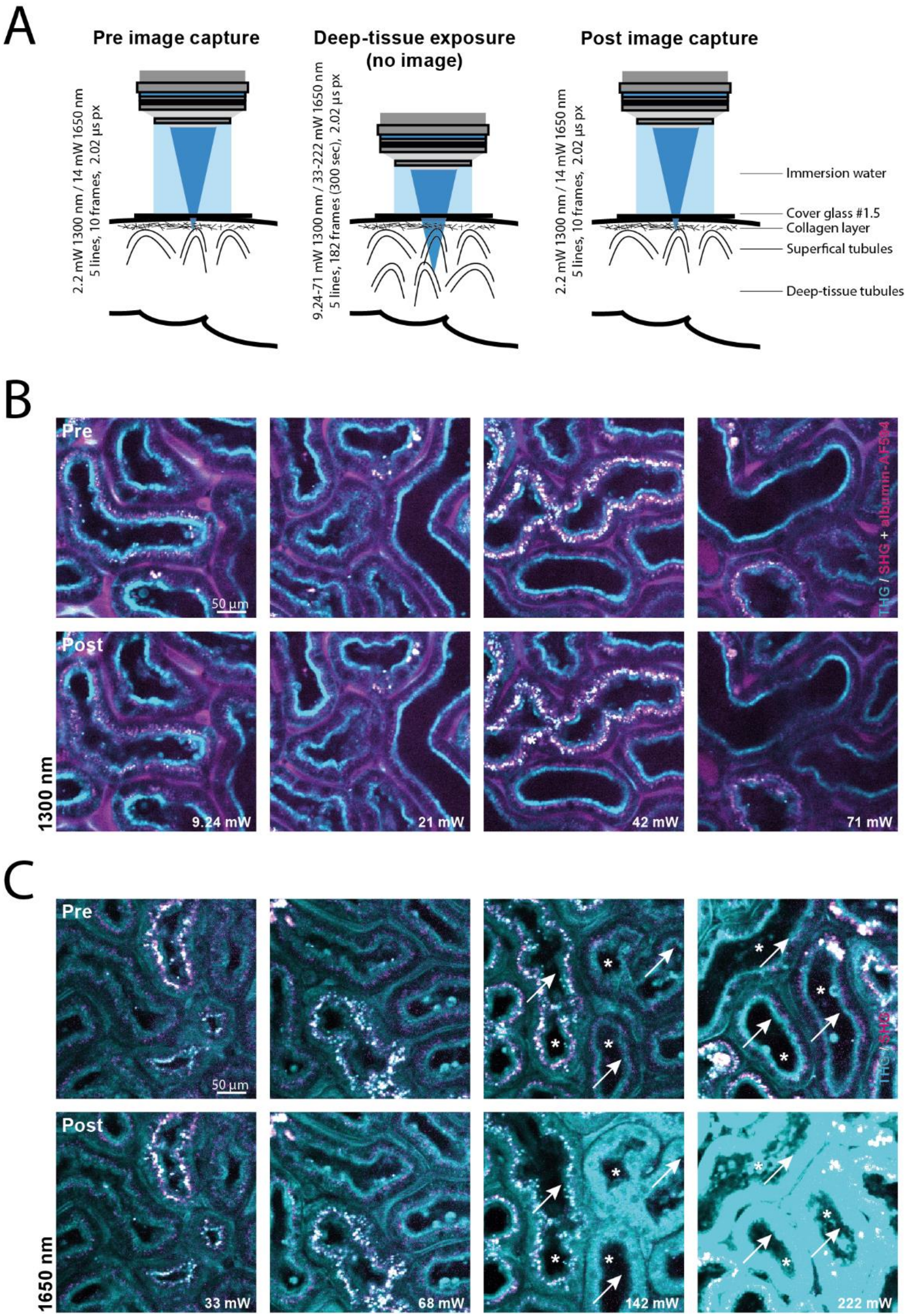
Linear toxicity limit calibration for continuous scanning in the live kidney (1300/1650 nm). **(A)** FOV at -250 µm below the most superficial renal tubule layer were exposed to 300 sec of continuous scanning with indicated average power under the objective, with **(B-C)** 10-frame average images pre- and post- exposure of the most superficial renal tubule layer of the same area. **(B)** Calibration of 1300 nm linear toxicity between 9.24-71 mW, using 2.2 mW for pre- and post- images, and **(C)** 1650 nm linear toxicity between 33-222 mW using 14 mW for pre- and post- images (1 MHz, 2.02 µs pixel dwell time, 5 line-average). All FOV were 281*281 pixel (141.62*141.62 µm). Mice were i.v. injected with albumin-AF594 to monitor blood flow if indicated. ➞ indicate areas with decline in THG signal in brush border, * indicate tubules with clear morphological damage.

To allow for heat reduction in the kidney, we next tested two delayed exposure methods that combined a high pulse energy with lower average powers under the objective. First, we applied a non-continuous approach via a duty cycle (DC), where after exposure of every frame one (DC2), two (DC3), or three (DC4) frame-lengths of wait-time was introduced. Secondly, we applied a continuous pulse-picker (PP) approach, which reduced the pulse-frequency from 1 MHz to 500 kHz (PP2), 250 kHz (PP4), or 100 kHz (PP10) with a respective 2-, 4- and 10-fold increase in the applied line-averaging. Although all methods resulted in equal numbers of pulses per pixel, only the PP and not the DC resulted in increased active imaging time with subsequent accumulation of additional background.

We next reduced the average applied power during deep-tissue exposure using 142 nJ pulses by applying one rest cycle or halving the pulse frequency, effectively reducing total average power to 71 mW. Imaging time was doubled in these experiments because the number of pulses applied was kept equal. This prevented the formation of damage in the superficial tissue (Figure S3A-B). In contrast, exposure to 222 nJ pulses with application of three rest cycles or by cutting the pulse frequency by a factor of 4 still resulted in damage, albeit with a reduction in total average power under the objective to below the previously determined safe threshold of 68 mW. Decreasing the pulse-frequency a 10-fold (to ∼22 mW average power), prevented formation of damage indicators at the cost of a 10 times higher imaging time for application of the same number of pulses (Figure S3A-B).

### Label-free imaging with ultra-short pulse SWIR excitation in the live kidney

The kidney has unique properties that allow label-free identification of tubular and glomerular structures using autofluorescence, and second- and third-harmonic generation (SHG/THG). SHG and THG are non-linear optical processes that produce emissions with half or one-third of the excitation wavelength respectively, of which SHG takes place in non-centrosymmetric molecules (*i.e.* collagen type I), and THG in refractive-index interfaces (*i.e.* lipid droplets, lysosomal structures, blood cells, and brush borders) (24). As the morphology and the mitochondrial density of tubular segments differ, label-free imaging of these harmonics and autofluorescence signals allow for identification of cell types. Therefore, they can be used for imaging of cellular and metabolic health (34, 35).

Using multi-modal 6-channel detection, SHG, THG, and different autofluorescence signals were separated using both 1300 and 1650 nm excitation (Figure 3). THG signals were especially strong in the blood circulation, renal tubular brush borders, and intracellular vesicles, likely because these locations contain abundant solid-liquid interfaces (1300 nm: ch1 (Figure 3, Figure S4A), 1650 nm: ch2 (Figure 3, Figure S4B)). Interestingly, 70kDa-Dextran-FITC (only detectable with 1300 nm: ch2 (Figure S4A)) displayed spatially separated labeling of the blood in relation to THG, with high pixel-counts at different locations in both channels. This shows that the THG signal is indeed specific for these solid-liquid interfaces and is indicative of blood cells rather than the fluorophore-conjugated dextran or albumin that visualizes plasma. The THG signal obtained with 1300 nm excitation suffers from less autofluorescence cross-over compared to the THG signal obtained with 1650 nm excitation, which can likely be attributed to the blue-shift of THG at 1300 nm. In depth, the THG signal was detectable at least up to 100 µm depth at 1300 nm excitation (XZ plot ch1, Figure S4A), while the THG-channel showed more aberrations in depth at 1650 nm (XZ plot ch2, Figure S4B). A possible explanation for this is green autofluorescence- or FITC interference.

**Figure 3:**
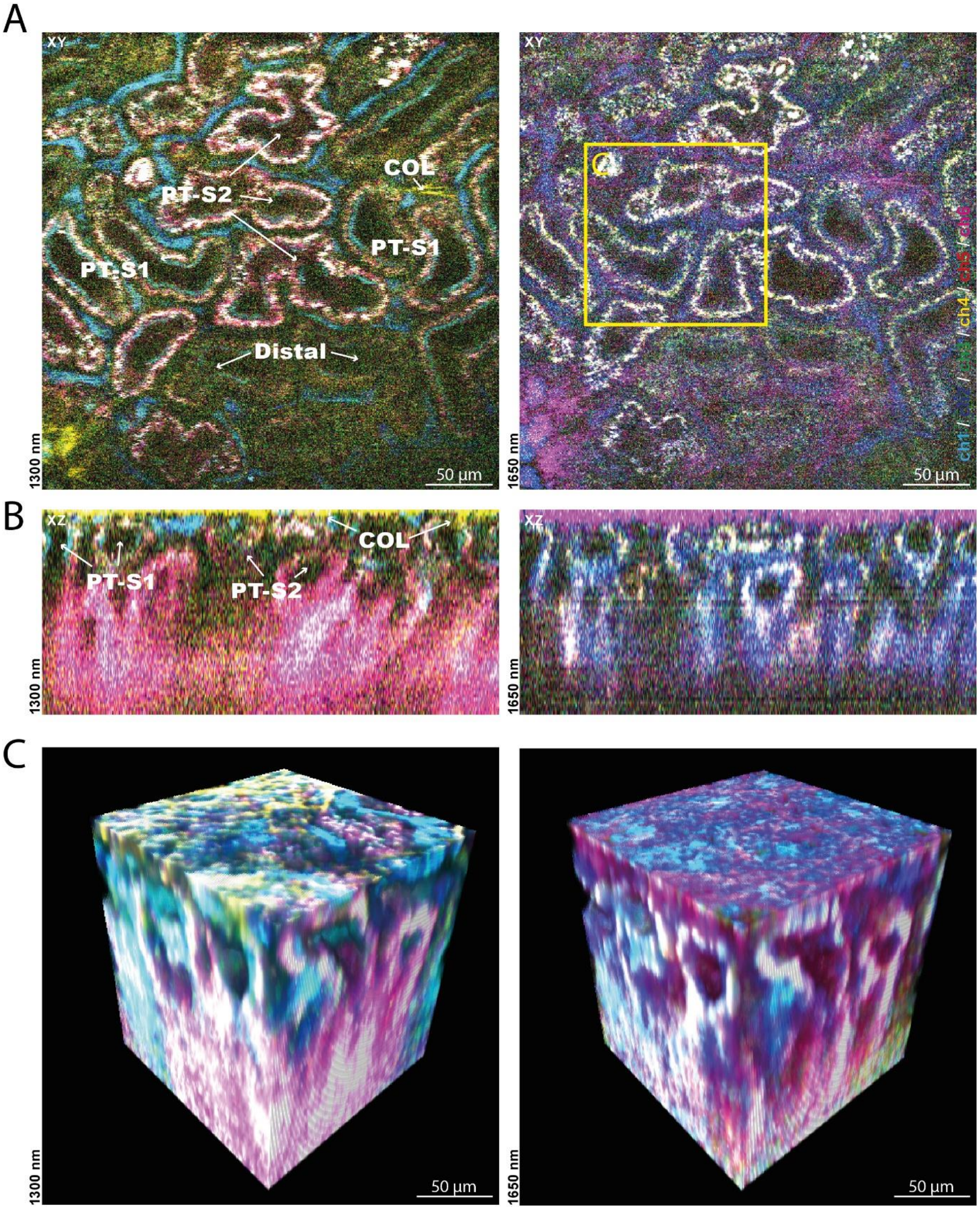
Label-free imaging of the live kidney (1300/1650 nm). **(A)** Composite 340×340 µm XY images of superficial kidney cortex (25 µm depth) of all 6 recorded channels in combination with **(B)** their respective 150 µm XZ plots for both 1300 and 1650 nm excitation. **(C)** 3D renders of the ROI depicted in (A), with enhanced contrast (0.35% saturation) and 2-pixel 3D median filtering in all planes of the z-stacks (134×134×150 µm). A multi-point exponential power-increase was used in depth of 2.9-36 mW for 1300 nm and 14-111 mW for 1650 nm. All images were 200 pixel background corrected. Mice were i.v. injected with 70kDa-Dextran-FITC (ch2 (1300 nm, 3P), ch1 (1650 nm, 4P)) to monitor blood flow as a marker of kidney health throughout the experiment.

The SHG signal in the kidney is particularly strong from collagen fibers, which are most abundant in the kidney capsule. Indeed, collagen fibers could be detected in the XY images of the SHG channel (marked with **COL**), and a very bright signal was present the top of the XZ plots in these channels (1300 nm: ch4, yellow; 1650 nm: ch6, magenta (Figure 3A, Figure S4, Movie S3-4)). As the SHG signal is particularly strong at the kidney surface, most of the signal captured by the SHG channels deeper in the kidney comes from autofluorescence with similar emission wavelengths, making aberrations in these SHG channels attributable to autofluorescence rather than SHG (Figure 3).

Autofluorescence was detectable in all channels of both excitation wavelengths and showed a clearly unique signature for different types of tubules (Figure 3, Figure S4, Movie S3-4, ch1-ch6). Metabolic molecules that are known to generate non-linear autofluorescence are *e.g.* NADH with peak emission at 460 nm (ch1), and FAD at 525 nm (ch2). Both NADH and FAD can be excited with 1300 (3P-excitation) and 1650 (4P-excitation) nm, and segment-specific autofluorescence was observed in both channels. Highly segment-specific autofluorescence can also be observed in ch5-6. Because this signal partly overlaps with the bright puncta in the THG channel, the red-emitting autofluorescence could originate from autophagosomal, lysosomal, or metabolic sources, not excluding the contribution of others. Using the relative contributions of the above-mentioned signals, different tubular signatures can be characterized.

Superficial proximal tubules can be either segment 1 (**PT-S1**) or 2 (**PT-S2**) (Figure 3A). Both have brush borders, which are identifiable as thin structures at the luminal side of the tubes in the THG channel. Of these, PT-S1 has the most pronounced brush border, which results in the strongest and broadest THG signal. Distal tubules (**Distal**) do not have brush borders, have smoother luminal surfaces, and contain fewer large autofluorescent vesicular structures, and THG is therefore much less pronounced in these segments. NADH/FAD autofluorescence is higher in PT compared to distal tubules, which is confirmed by our observation that ch1 and ch2 autofluorescence correlates with THG signal in the brush border. Lastly, red-emission autofluorescence (*i.e.* ch5 and ch6) is discriminative between PT-S1 and PT-S2 segments, with higher presence in PT-S2, while it is almost undetectable in distal segments (Figure 3A-B).

All autofluorescence signals show aberrations going deeper in the kidney with the redshifted channels most affected. Aberrations in autofluorescence signals were less pronounced for 1650 nm excitation compared with 1300 nm excitation, making 1650 nm excitation more suitable for label-free deep-tissue imaging of the live kidney (Figure 3B-C, Movie S3-4).

### Increased imaging depth of using ultra-short pulse SWIR excitation in live kidney imaging

To study if 3P-IVM results in increased imaging depth, mice that express tdTomato-labeled DCT segments were imaged with 2P-IVM (1050 nm) and 3P-IVM (1300, 1650 nm). At increasing depth, 1050 nm excitation suffers most aberrations, with fewer present in 1300 nm excitation, and least in 1650 nm excitation (Figure 4A). Lines were drawn with the center of the line placed perpendicular on the basolateral cellular membrane (Figure 4B). Profile plots were generated every 25 µm in depth for all stacks and excitation wavelengths (Figure 4C, data is shown from 1650 nm excitation at 25 µm depth).

**Figure 4:**
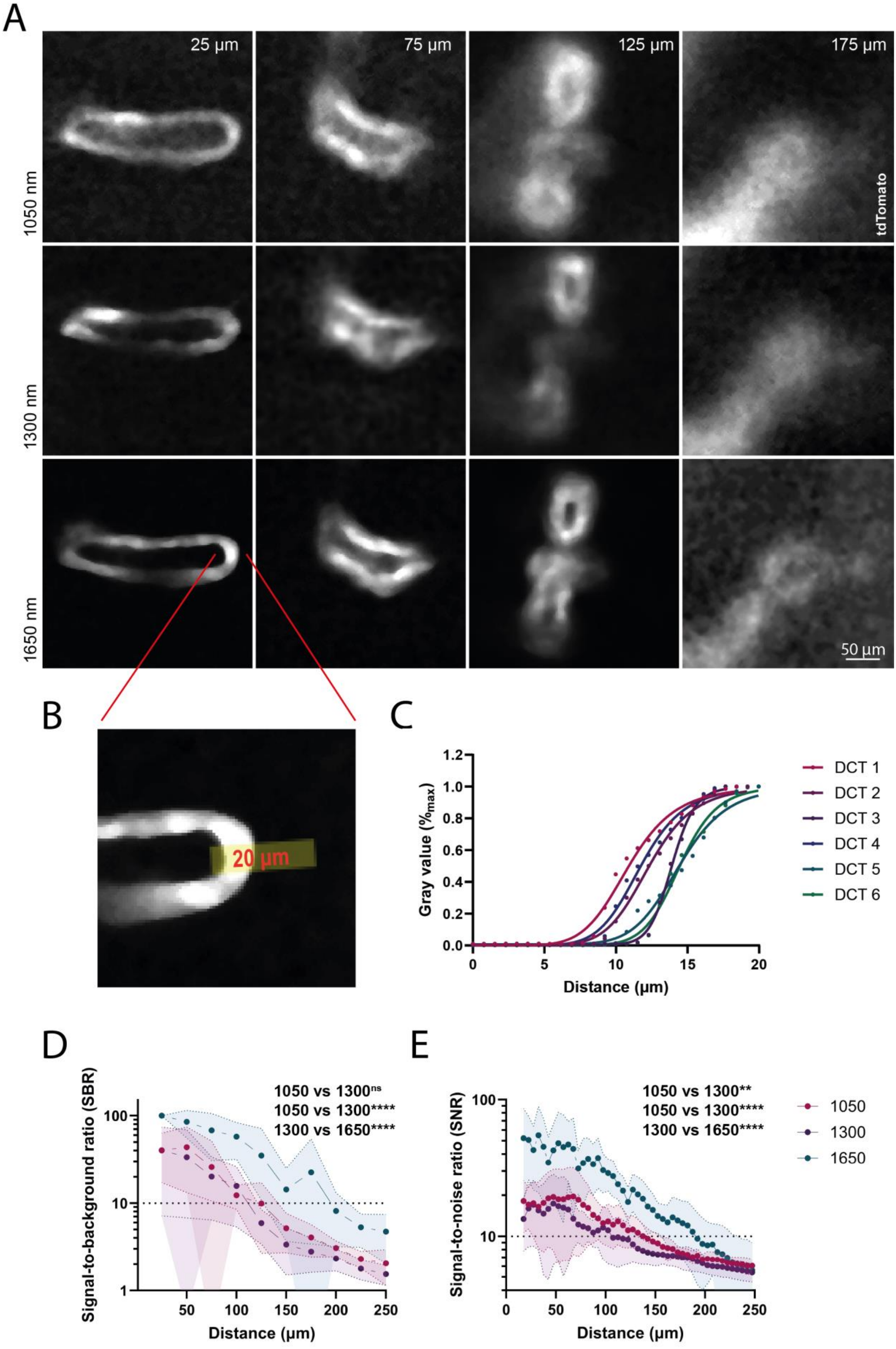
3P-IVM results in increased maximal imaging depth in live kidney imaging. **(A)** 3pixel-median filtered images of DCT segments (ch4, gray, tdTomato) at indicated depths using 1050 nm (80 MHz, 2P), 1300 nm (1 MHz, 3P), and 1650 nm (1 MHz, 3P) excitation shows that 3P excitation has fewer visible effects of aberrations, with best results for 1650 nm. **(B)** Enlarged section of (A) with a 10 pixel wide 20 µm line-plot overlay depicted used for quantification of (C-D). **(C)** Grey-values depicted as percentage of max, and corresponding sigmoidal fits, of line-plots of 6 DCT segments at 25 µm depth using 1650 nm excitation. **(D)** SBR calculated from (A-C) for all three wavelengths with a SBR of 10 depicted as a dotted line. **(E)** SNR calculated from (A-B) for all three wavelengths with a SNR of 10 depicted as a dotted line. 6 DCT segments from 3 animals (2 per animal) were imaged in z-stacks using all three indicated excitation protocols, data is depicted at mean ± SD in (D-E).

Calculated specific local signal-to-background ratios (SBR) showed that 1650 nm excitation had significantly higher SBR from compared with 1050 and 1300 nm excitation (Figure 4D). The depth at with the SBR dropped below 10 was approximately 125 µm for 1050 and 1300 nm, and just below 200 µm for 1650 nm (Figure 4D). Moreover, SNR was higher for 1650 nm compared with 1300 and 1050 nm excitation, with a SNR>10 <190 µm depth for 1650 nm, <105 µm depth for 1300 nm, and <137.5 µm depth for 1050 nm (Figure 4E). In line with our results from label-free imaging, this indicates that 1650 nm excitation results in sharpest images and best light penetration during deep-tissue imaging.

### Quantification of DCT length using ultra-short pulse SWIR excitation in live kidney imaging

Next, whole DCT segments were imaged using 1650 nm 3P-excitation of tdTomato signal, and the length of the imaged DCT segment was quantified (Figure 5A-B). As control, DCT-tdTom kidneys were cleared, and imaged with confocal microscopy (Figure 5C). Measured DCT lengths were comparable between 3P-IVM and *ex vivo* cleared kidney (Figure 5D).

**Figure 5:**
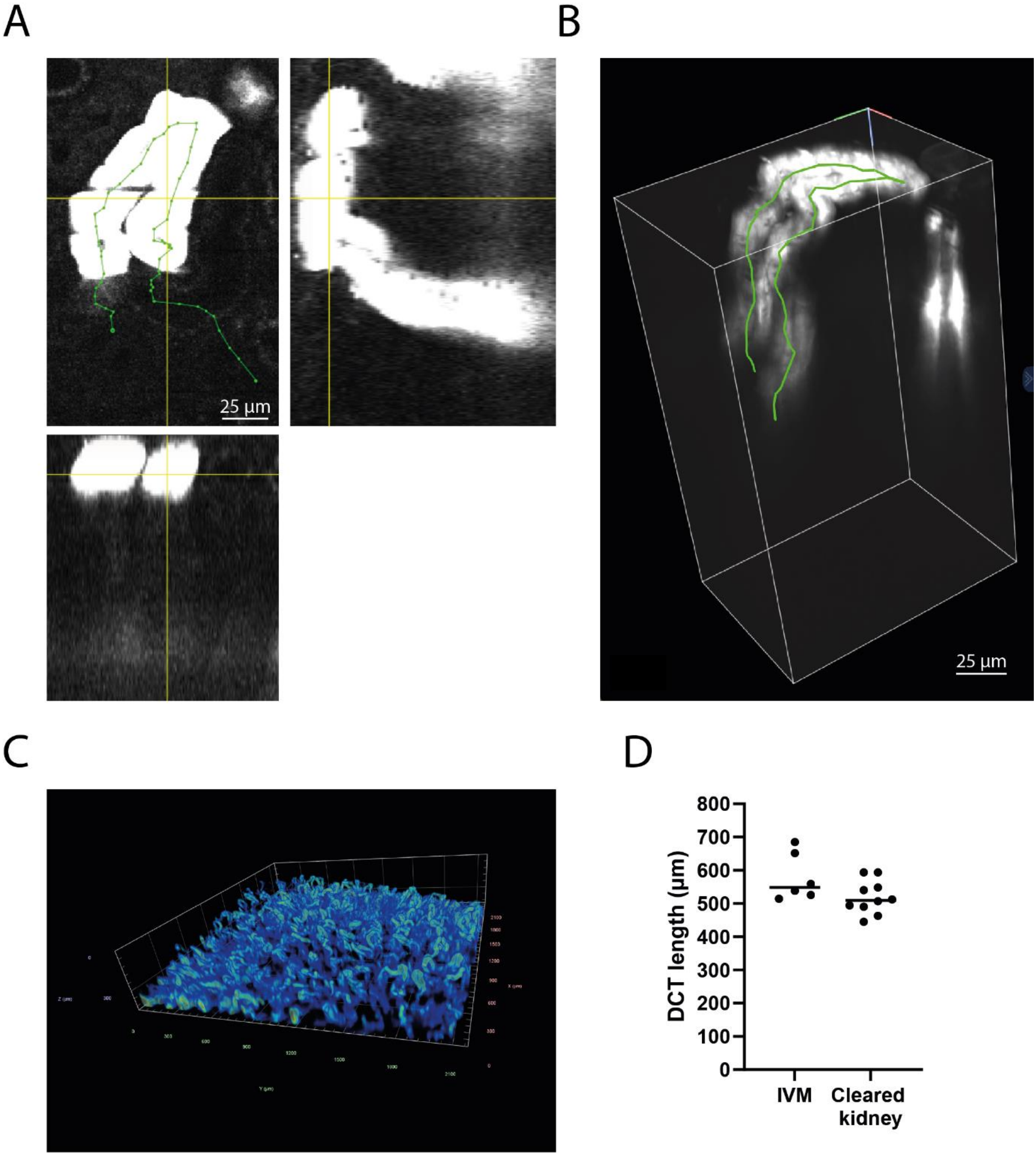
DCT length can be measured with live kidney imaging using 1650 nm 3P-IVM. **(A)** An XY image and corresponding YZ/XZ plots of a single DCT segment using the SNT plugin in FIJI. **(B)** 3D render of DCT segment depicted in (A) generated using the Big Volume Viewer connected to the SNT plugin. **(C)** ARIVIS render (display volume, opacity double bandpass, fire LUT) of DCT segments (tdTomato) in >2×2 mm stitched confocal image of superficial cleared kidney. **(D)** Comparison quantification of DCT length of multiple segments in live animals (3P-IVM, 1650 nm excitation) with cleared kidney (confocal imaging) shows no difference.

### Detection of glomeruli using 3P-IVM in the live kidney

The most well-known limitation of the use of 2P-IVM for live kidney imaging is the difficulty of detecting glomeruli in adult mice as they generally lie deep in the kidney cortex. Moreover, the abundant presence of hemoglobin in glomeruli causes signal attenuation during fluorescence transmission due to light absorption (8, 35). As the glomerulus is constantly perfused with blood and is surrounded by collagen, we hypothesized that combined SHG/THG signals could be applied for label-free imaging of the glomerulus. Indeed, glomerular structures appear as a circular void in the autofluorescence and THG channel with high THG signal in the middle (likely blood), and a very thin layer of SHG signal at the border using either 1300 or 1650 nm excitation (Figure 6A-B). Glomerular structures could be detected at least up to 265 µm in depth using the superior 1650 nm excitation and plasma-contrast agent albumin-AF680, but the sharpness of the structures decreased with depth (Figure 6C-D). Consistent with this, capillary borders could not be identified beyond 200 µm (Figure 6C-D).

**Figure 6:**
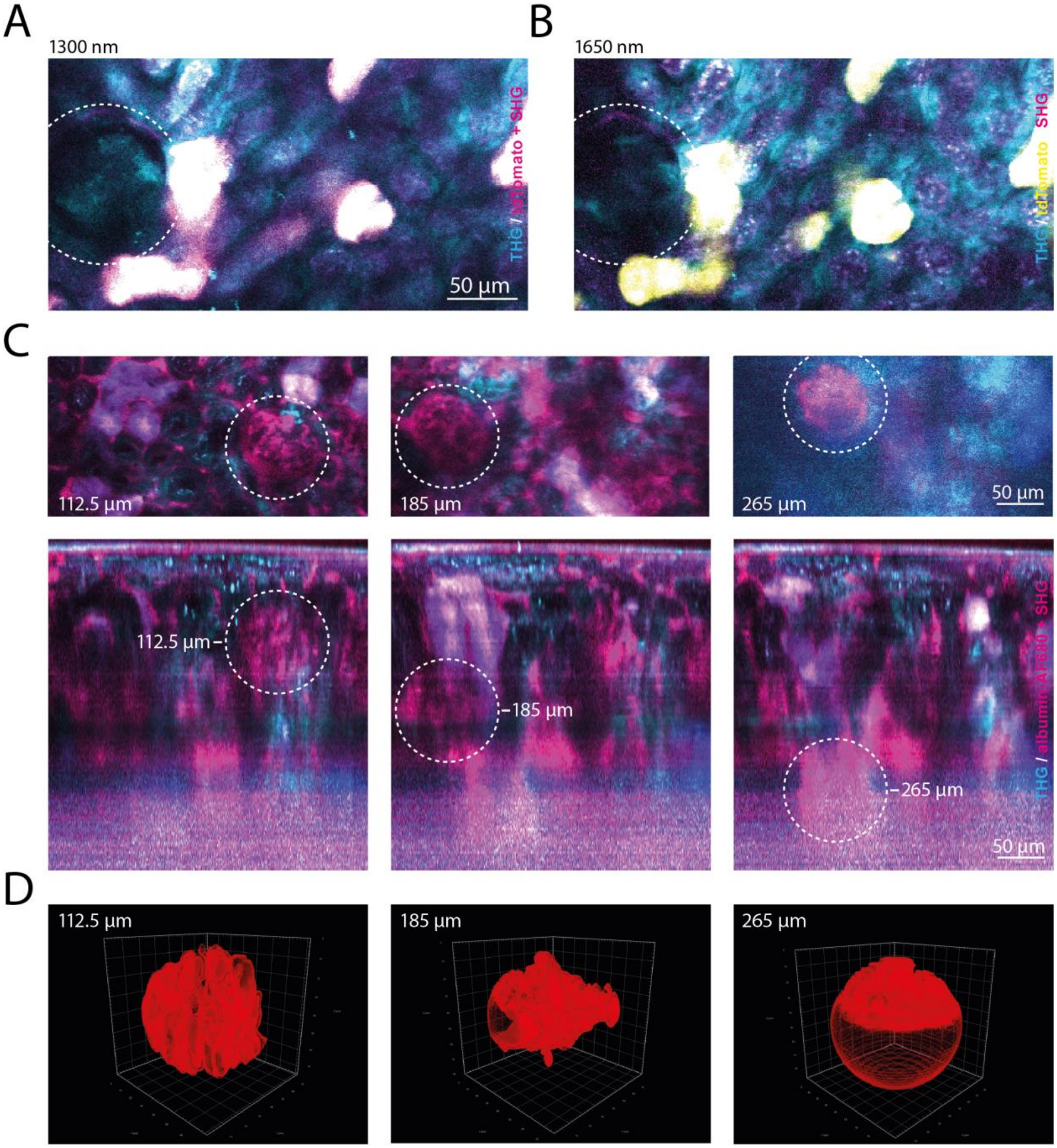
Live glomeruli can be detected up to depths of 265 µm using 3P-IVM. (A-B) 3-slice average images (90-95 µm depth) were depicting the center of the same glomerulus imaged label-free with 1300 **(A)** and 1650 **(B)** nm excitation. ch1 (cyan, THG), ch3 (yellow, tdTomato), and ch4 (magenta, tdTomato + SHG) were depicted for (A), and ch2 (cyan, THG), ch3 (yellow, tdTomato), and ch6 (magenta, SHG) were depicted for (B). **(C)** Unfiltered XY images, and XZ plots of glomeruli were depicted at different z-depths from one z-stack of one FOV after injection of albumin-AF680 using 1650 nm excitation. Contrast was adapted at different z-depths to match approximate counts per image and ch2 (cyan, THG), ch3 (blue, tdTomato), and ch6 (magenta, SHG + AF680) were depicted. **(D)** ARIVIS renders (display volume, opacity double bandpass) of 3D-median filtered (3×3×2pixel) glomeruli-containing ROIs (ch6, AF680) made with the BoneJ plugin of FIJI.

### The use of 3P-IVM to monitor glomerular filtration and glomerular leakage in the live kidney

Glomeruli were located using deep-tissue scanning with 1300 and 1650 nm excitation using label-free imaging (SHG, THG, autofluorescence, Figure 7A). To visualize glomerular perfusion, we intravenously injected the fluorophore-conjugated albumin (AF594 for 3P-excitation with 1300 nm, AF680 for 3P-excitation with 1650 nm) (Figure 7B). An ROI was drawn around the glomeruli, and the albumin signal was quantified in the AF594/AF680-specific channel. This signal showed that albumin in the glomeruli could clearly be detected at depths between 120-180 µm, and that it was stably present for at least 80 sec after the first bolus (Figure 7C). Although quantification of glomerular perfusion was similar for 1300 and 1650 nm excitation (Figure 7C), 1650 nm excitation combined with albumin-AF680 showed superior contrast and sharpness to 1300 nm excitation combined with albumin-AF594 (Figure 7A-B). Using 1650 nm excitation, glomerular albumin leakage could be observed when glomeruli were damaged by exposing the glomerulus to non-linear laser toxicity (Figure 7D-E, Movie S5), showing the applicability of this technique to study deep-tissue glomerular damage.

**Figure 7:**
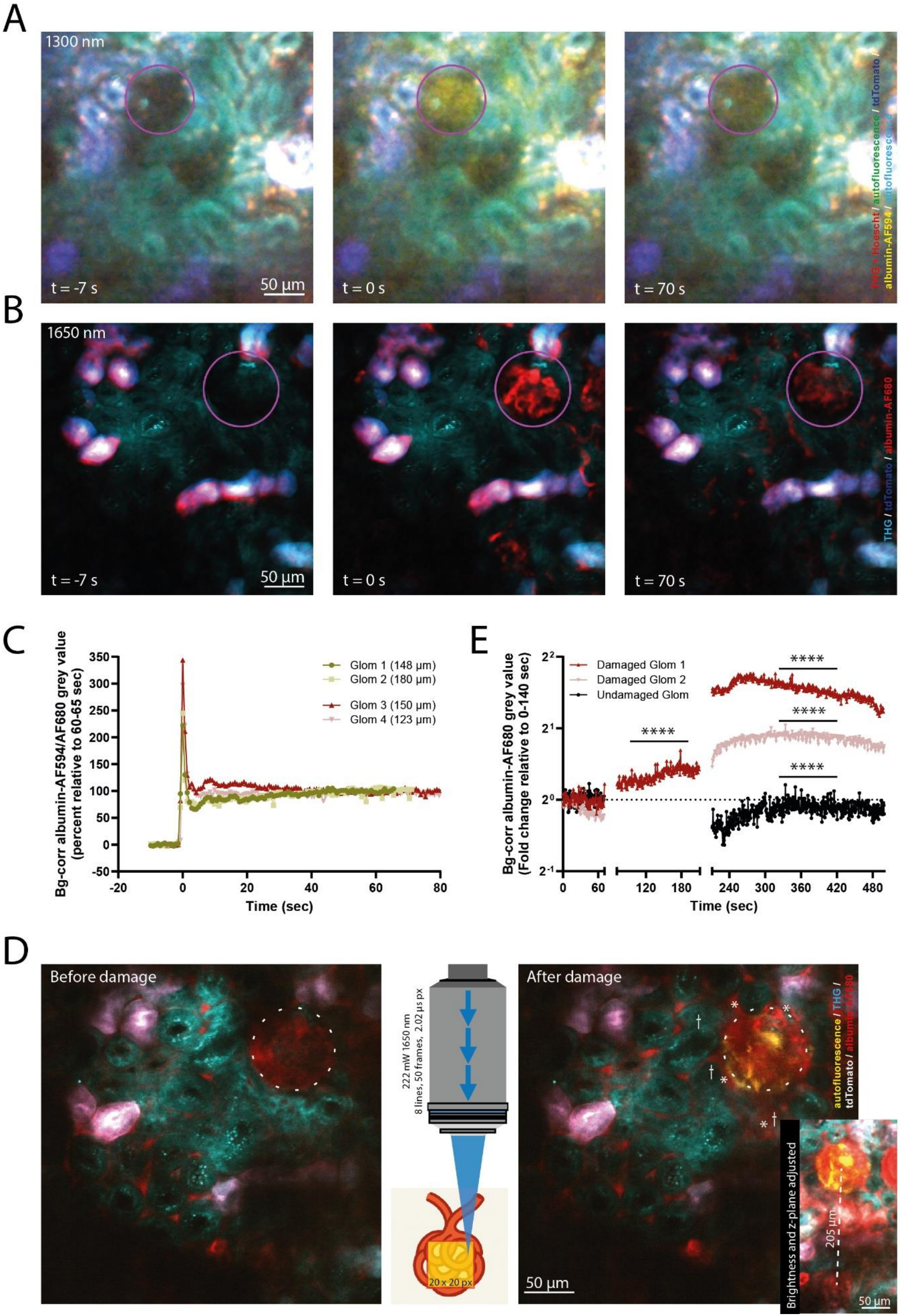
Glomerular filtration and albumin leakage can be observed and quantified in live adult kidney using 3P-IVM. **(A-B)** Images of a glomerulus from a t-series during live injection of fluorophore-conjugated albumin. **(A)** A t-series with line-average 1 of a FOV containing a glomerulus (-180 µm depth) was recorded using 1300 nm excitation during which Albumin-AF594 was injected i.v. at t=0. Single 3pixel-median filtered frames from ch4 (yellow, AF594) were merged on the 3pixel-median filtered average of the complete t-series of ch1 (red, THG + Hoechst), ch2 (green, autofluorescence), ch3 (blue, tdTomato) and ch6 (cyan, autofluorescence). **(B)** A t-series with line-average 1 of a FOV containing a glomerulus (-123 µm depth) was recorded using 1650 nm excitation during which Albumin-AF680 was injected i.v. at t=0. Single 3pixel-median filtered frames from ch5 (red, AF680 + tdTomato) were merged on the average of the complete t-series of ch2 (cyan, THG) and ch3 (blue, tdTomato). **(C)** Quantification of background corrected AF594 or AF680 signal in circular ROI drawn around center of glomerulus (A, B). **(D)** 50-frame average images (ch1 (yellow, autofluorescence (damage), ch2 (cyan, THG), ch3 (gray, tdTomato), ch5 (red, AF680 + tdTomato)) of glomerulus are depicted before and after an 20×20 pixel area in the glomerulus was exposed to 222 mW 1650 nm excitation (800 photons/pixel). In the post-exposure image, an additional box is depicted with slightly altered z-plane, and adjusted brightness and contrast to show a neighboring undamaged glomerulus at 205 µm distance. **(E)** Quantification of background corrected AF680 signal in circular ROI drawn around center of glomerulus pre- and post- exposure of a 20×20 pixel area in the glomerulus to 222 mW 1650 nm excitation (first to 100 photons/pixel (glom 1 only), followed by 800 photons/pixel (glom 1 and 2). † indicate intact tubules, * indicate areas with albumin leakage.

## Discussion

In this study, we developed imaging protocols for the use of three- and four-photon excitation in live multi-modal kidney imaging, and applied these protocols to image DCTs and glomeruli in living adult mice. Our approach resulted in a 2-fold increase in imaging depth over conventional 2P-IVM, allowing the visualization of complete DCT tubules. Moreover, our results show that glomeruli can be detected up to 250 µm in the kidney cortex and that glomerular damage can be quantified. In our experimental set-up, the use of 1650 nm is superior to 1300 nm for 3P deep-tissue imaging, resulting in both sharper images and better light penetration. Altogether, these results establish 3P-IVM as a novel state-of-the-art imaging technique to study kidney physiology and disease.

The kidney is among the most complex tissues to achieve high-resolution images at greater tissue depths for two major reasons. The kidney is covered by the renal capsule which consists of dense irregular connective tissue, and the kidney cortex itself is densely packed with glomeruli and convoluted tubules (with a 30-40 μm outer diameter). Kidney imaging requires light to pass through both the renal capsule and several fluid-filled tubular structures, causing extensive light scattering and aberrations due to refractive-index mismatches. Therefore, 2P-IVM usually suffers from severe aberrations at depths >100 µm, limiting its application to the outermost layer only (3, 4, 6). Using ultra-short femtosecond laser pulse excitation imaging, we increased imaging depth to >250 µm. Therefore, we were able to image whole distal convoluted tubule segments in living animals. For tdTomato-labelled tubules, 1650 nm excitation provided superior signal-to-background and signal-to-noise ratio compared with 1300 nm, showing better tissue penetration for 1650 nm excitation. This could partly be explained by inefficient out-of-focus 2P-excitation of tdTomato using 1300 nm excitation, which is far less likely to happen with 1650 nm excitation. However, similar aberrations were also seen in label-free imaging when only harmonics and autofluorescence were considered, or in experiments where deep-tissue glomerular filtration was monitored.

Our study also demonstrates the applicability of 3P-IVM to detect glomeruli located deeper in the cortex, making 3P-IVM broadly applicable to study glomeruli in mouse models of any age. 2P-IVM studies into the glomerulus have mostly been performed in young animals, because glomeruli are localized at the limits of current technology (6, 8, 36). 3P-IVM increased the penetration depth >2-fold and therefore is particularly powerful to study murine models that require the use of adult animals that have relatively deep-tissue glomeruli (*e.g.* chronic kidney disease, late-onset glomerular disease). The introduction of 3P-IVM will thus enable long-term monitoring of the glomeruli (>week), the use of adult murine models, and imaging of many glomeruli within a limited area.

Our experimental approach demonstrates that 3P-IVM offers unique properties for label-free imaging. For example, the autofluorescence signal can be used to perform metabolic measurements and identify tubular segments in kidney IVM. Indeed, fluorescence lifetime imaging of NAD(P)H revealed cell type-specific metabolic signatures that distinguish proximal and distal tubules *in vivo*, while intensity measurements of NAD(P)H and flavoprotein (FAD-associated) autofluorescence discriminate proximal tubular subsegments (S1 versus S2) (34, 35). This autofluorescence signal showed distinct patterns in proximal tubule (PT) S1 segments and PT S2 segments, indicating that S1 and S2 segments can be identified in a label-free manner. Distal segments are also identifiable in a label-free manner, as they show no apical THG signal due to their lack of a brush border. Additionally, SHG is strong in collagen fibers, and we now showed that it can distinctly be detected around glomeruli with 3P-IVM deep-tissue imaging. In combination with the glomeruli-specific low autofluorescence and THG profile, this can now be used to detect deep-tissue glomeruli with label-free imaging. Moreover, as kidney fibrosis is associated with collagen deposition, 3P-IVM will extent the possibilities of SHG to be used as an label-free approach to quantify live fibrosis (37).

The applications of 3P-IVM can be further enhanced using transgenic animal models expressing fluorescent markers or the intravenous injection of fluorescent dyes. As proof-of-concept, we quantified DCT length using mice with DCT-specific tdTomato expression. The observed length of 579 µm is in line with our measured, as well as previously reported, DCT length in optically cleared kidney tissues (11, 38, 39). Another application was demonstrated by the injection of fluorescent-conjugated albumin to monitor deep-tissue glomerular leakage. Although 2P-IVM has extensively been used to study glomerular filtration in the past (6, 8–10), the increased light penetration of 3P-IVM greatly expands the applicability of 3P-IVM to be used as a technique to study glomerular damage. Based on our results, future studies could even explore the possibility to use THG to study glomerular damage in a label-free manner.

To prevent laser-induced tissue damage in our imaging protocol, we have performed extensive toxicity testing. Our experiments demonstrate that THG provides a useful tool to monitor kidney health. Decreased apical THG signal, indicating damage to the brush border of the proximal tubules, was the first sign of tissue damage across our experiments. We therefore applied this decrease in THG signal to determine the maximal energy that could be used in our imaging protocol. The non-linear toxicity threshold that we report here (2.2-2.9 nJ for 1300 nm; 16-18 nJ for 1650 nm excitation) allows for imaging of 3-minute time-series, are in line with other reports using similar approaches (13, 31, 32, 40). These thresholds might not be applicable to markedly longer continuous imaging protocols, as non-linear photodamage is exposure-time dependent, with longer dwell times or repeated scanning increasing the probability of focal photodamage even at constant pulse energy (12, 32, 40). This is also evident from our data, where we show that if only 250 pulses are required for an exposure, the 1300 nm toxicity threshold increases >2-fold to 6.0 nJ.

The absolute maximal imaging depth of 3P-IVM could potentially be increased further, as we only imaged in depth using up to 20% of maximal available power with 1300 nm excitation (*i.e.* 71 nJ pulses, 1MHz), and 66% of maximal available power with 1650 nm excitation (*i.e.* 142 nJ pulses, 500 kHz). Linear toxicity was not observed for 1300 nm excitation, supported by previously performed simulations and measurements in the brain, where the maximum temperature starts to rise above the normal body temperature of 37 °C at 80 mW average power, and damage was seen at 150 mW (32). Although more power could be applied without causing damage, massive autofluorescence interference at 71 mW with 1300 nm excitation made this impractical. For 1650 nm excitation, we report that continuous scanning using up to 68 mW of average power is safe, and imaging with a pulse energy of up to 142 nJ could be compensated with implementation of duty cycles or pulse-frequency reduction. Going even higher, application of 222 nJ pulses could not be compensated with implementation of duty cycles or pulse-frequency reduction that keep the average power <68 mW. In line with literature, further reduction of the average power under the objective to 22 mW, by pulse-frequency reduction to 100 kHz for 222 nJ pulses, prevented formation of heating damage (12). However, reducing the pulse frequency this far is not possible for many experiments, as the 10-fold extension in integration time make the measurement slow and potential motion artifacts worse. Examples of specific imaging approaches that could successfully make use of the higher available pulse energy are the use of adaptive imaging to optimize illumination power at each point in a volume (41), and the recently developed three-photon ultra-deep imaging system (42). This makes that the differences in deep-tissue imaging between 1300 nm and 1650 nm excitation may become even larger in favor of 1650 nm excitation.

The strengths and limitations of 3P-IVM are apparent. The use of SWIR light as an excitation source reduces aberrations dramatically compared with 2P-IVM. Developments in detector gating could even allow for intra-channel separation of harmonics (femtosecond-picosecond range) and fluorescence (millisecond range), decreasing intra-channel interference and extending the detection possibilities even further. This is especially true for 1300 nm excitation, where the SHG signal overlaps with commonly used red emission, and is at risk of overshadowing red fluorophores near the surface of the kidney. Moreover, detector gating could also increase the applicability of deep-tissue SHG, because it will prevent high autofluorescence interference and aberrations.

In conclusion, this study shows that 3P-IVM allows the visualization and study of glomerular and tubular structures and function >250 µm in the live kidney cortex, which opens up a new area of the kidney cortex for live imaging. In detail, 1650 nm excitation was superior to 1300 nm excitation for all applications in the live kidney. Moreover, we show the applicability of 3P-IVM for multi-modal label-free imaging, where it can be used to study kidney perfusion and tubular health, discriminate between segment identities, locate glomeruli, and quantify fibrosis. Altogether, these findings highlight the potential of 3P-IVM, not only as a valuable tool to study deep-tissue glomerular function and nephron remodeling *in vivo*, but also as a powerful technique to study kidney fibrosis and perfusion defects in a label-free manner.

## Acknowledgements

The authors thank the Radboudumc Technology Center Microscopy for use of their microscopy facilities, the Radboudumc Technology Center Preclinical imaging for the use of their animal care and surgical facilities and excellent technical support, and NL-BioImaging for the use of their infrastructure and network.

