## Supplemental information for "3-photon intravital imaging to quantify tubule length and glomerular function in the kidney of live animals"



***Figure S1: Harmonics as a marker for non-linear toxic effects in the live kidney.***
***Figure S2: Low-power non-linear toxicity limit calibration in the live kidney (1300/1650 nm).***
***Figure S3: Linear toxicity limit calibration for non-continuous scanning in the live kidney (1650 nm).***
***Figure S4: Separated channels of label-free imaging in the live kidney (1300/1650 nm).***

***Movie S1: Harmonics as a marker for non-linear toxic effects in the live kidney.***
***Movie S2: Non-linear toxicity limit calibration in the live kidney (1300/1650 nm).***
***Movie S3: Z-stack fly-through of label-free imaging of the live kidney (1300/1650 nm).***
***Movie S4: 3D renders of label-free imaging of the live kidney (1300/1650 nm).***
***Movie S5: Albumin leakage after glomerular damage imaged 123 µm below kidney surface.***

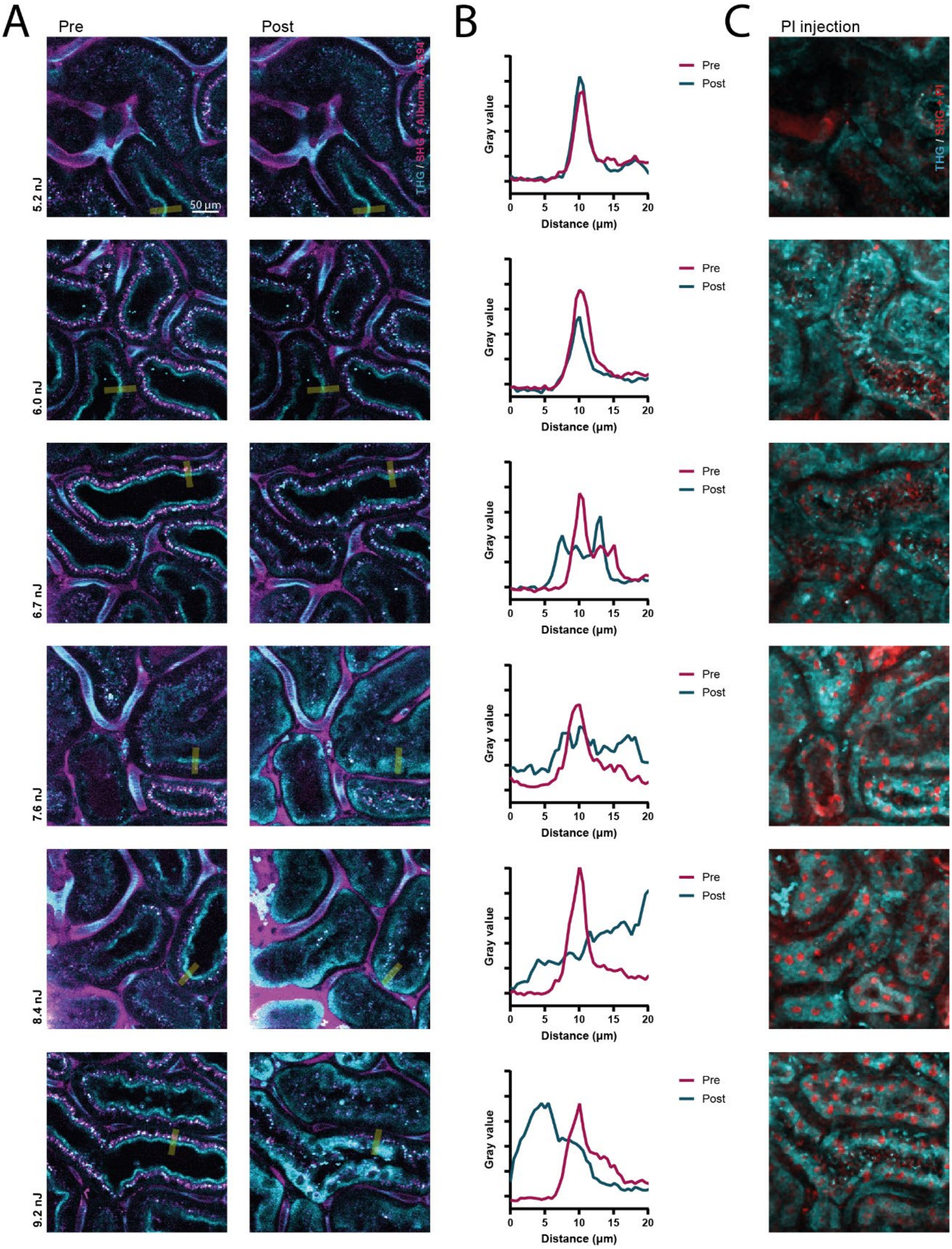


***Figure S1: Harmonics as a marker for non-linear toxic effects in the live kidney. (A)*** *5-frame average projections of live kidney (>5 min after i.v. administration of albumin-AF594) pre- and post- laser exposure using excitation wavelength of 1300 nm and 2.0 nJ pulse energy under the objective (ch1 (cyan, THG), ch4 (magenta, SHG + albumin-AF594)). In between, FOV were exposed to 8.72 sec of continuous scanning (5 frames, 1 MHz, 2.02 µs pixel dwell time, 5 line-average) to pre-defined and indicated pulse energy under the objective.* ***(B)*** *Line plots of ch1 over the yellow lines indicated in panel A.* ***(C)*** *Maximal projections of 10-frame 25 µm z-stacks of live kidney (>10 min after i.v. administration of PI) of the same area as in panel A using excitation wavelength of 1300 nm and 2.0 nJ pulse energy under the objective (ch1 (cyan, THG), ch4 (red, SHG + PI). All FOV were 281*281 pixel (141,62*141,62 µm).*

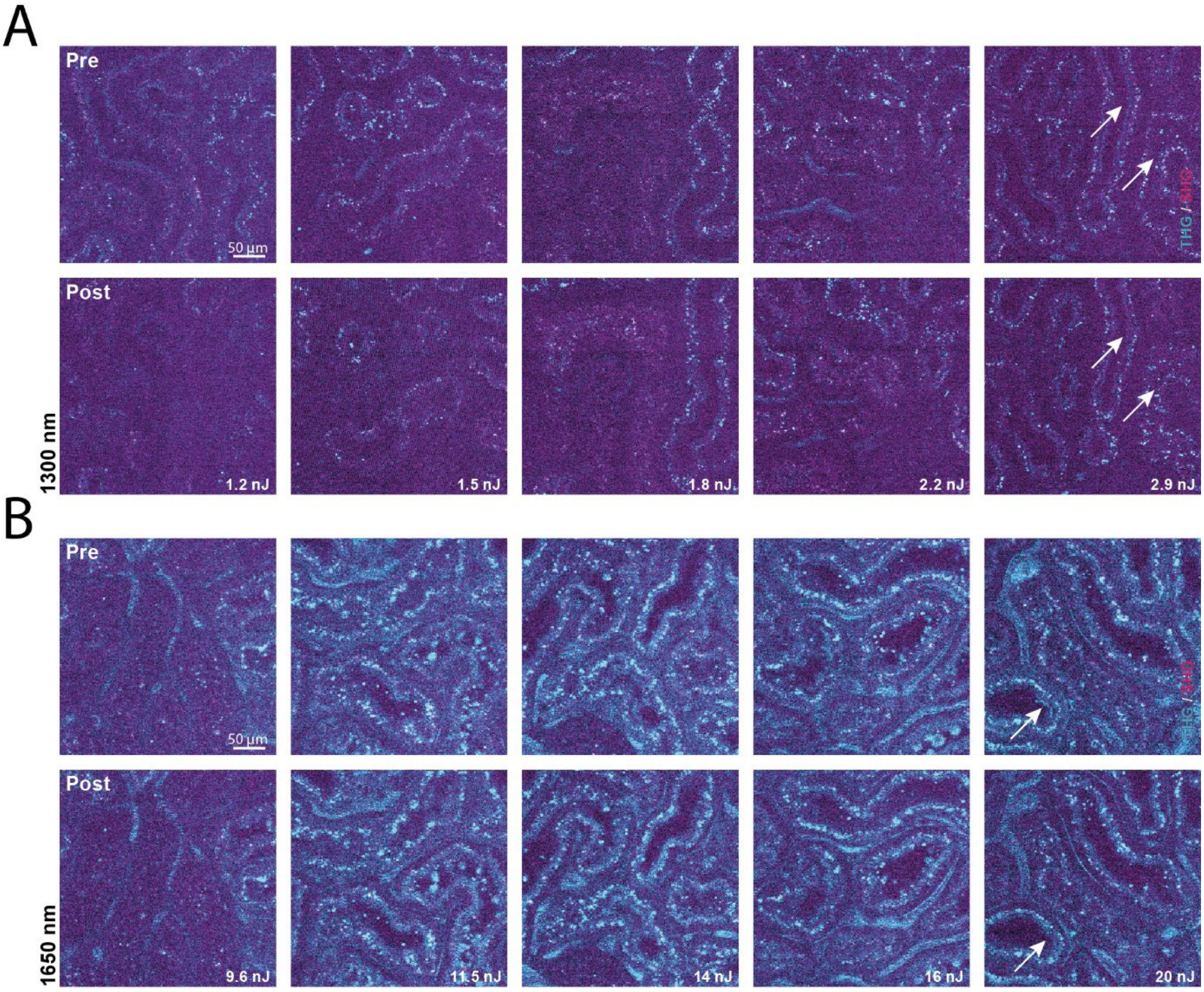


***Figure S2: Low-power non-linear toxicity limit calibration in the live kidney (1300/1650 nm). (A-B)*** *Single-frame images pre- and post- exposure of FOV to 180 sec of continuous scanning (1 MHz, 2.02 µs pixel dwell time, 5 line-average) to pre-defined and indicated pulse energy under the objective.* ***(A)*** *Calibration of 1300 nm non-linear toxicity between 1.2-2.9 nJ using 1.2 nJ for pre- and post- images, and* ***(B)*** *Calibration of 1650 nm non-linear toxicity between 9.6-20 nJ using 9.6 nJ for pre- and post- images. All FOV were 281*281 pixel (141,62*141,62 µm). Depicted channels are for (A) ch1 (cyan, THG), ch4 (magenta, SHG (+ albumin-AF594)), and for (B) ch2 (cyan, THG), ch6 (magenta, SHG). ➞ indicate areas with decline in THG signal in brush border.*

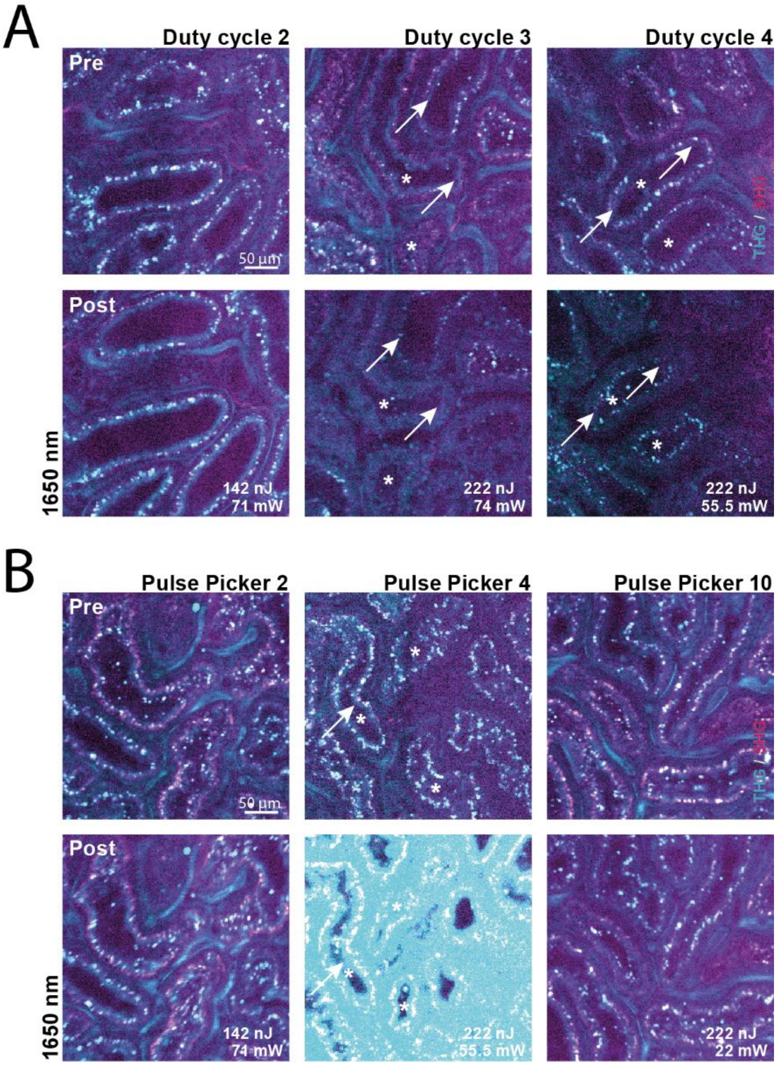


***Figure S3: Linear toxicity limit calibration for non-continuous scanning in the live kidney (1650 nm). (A-C)*** *10-frame average images of superficial kidney pre- and post- exposure of FOV exposed to 10-50 min discontinued scanning at 250 µm depth to pre-defined and indicated average power under the objective.* ***(A)*** *Determination of 1650 nm linear toxicity using 142 and 222 nJ pulses under the objective in combination with duty cycle (DC2: 1 cycle on/1 cycle off, DC3: 1 cycle on/2 cycles off, DC4: 1 cycle on/3 cycles off) or* ***(B)*** *pulse picker (PP2: 500 kHz, 2.02 µs pixel dwell time, 10 line-average, PP4: 250 kHz, 2.02 µs pixel dwell time, 20 line-average, PP10: 100 kHz, 2.02 µs pixel dwell time, 50 line-average) using 14 mW for pre- and post- images (1 MHz, 2.02 µs pixel dwell time, 5 line-average). All FOV were 281*281 pixel (141,62*141,62 µm). Pulse energy and average power under the objective are indicated for each experiment. ➞ indicate areas with decline in THG signal in brush border, * indicate tubules with clear morphological damage.*

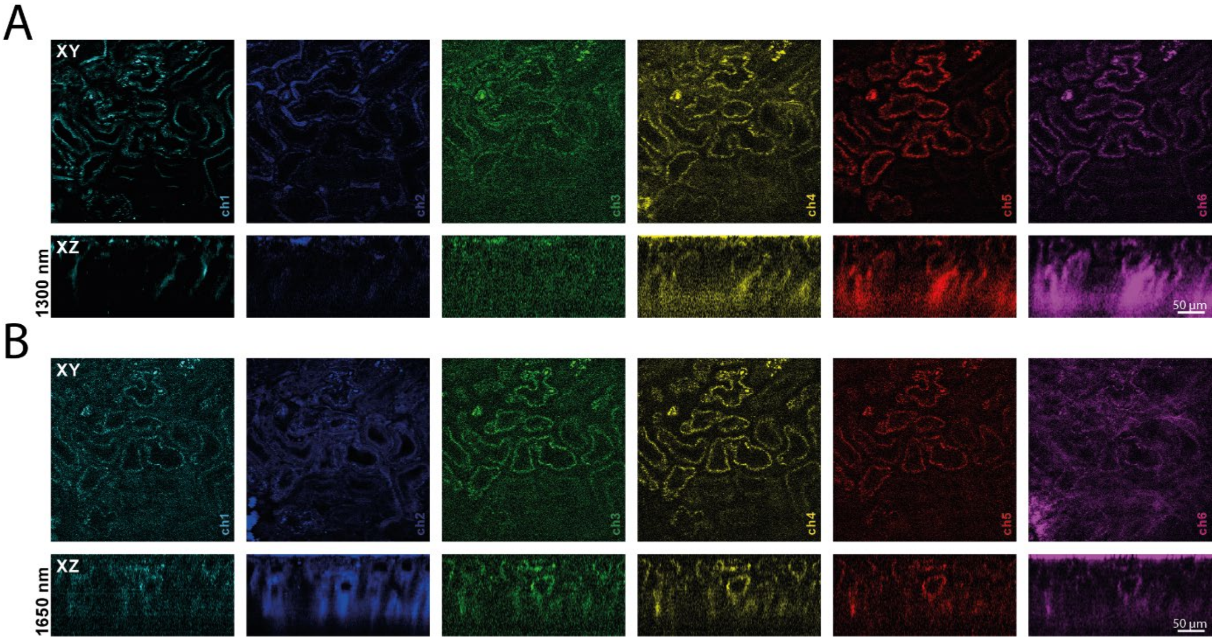


***Figure S4: Separated channels of label-free imaging in the live kidney (1300/1650 nm). (A)*** *XY images and XZ plots of isolated channels from (Figure 3) are depicted for 1300 nm (A) and 1650 nm* ***(B)*** *excitation. All XY images had a FOV of 340x340 µm, and were 200 pixel background corrected. XZ and YZ plots were 135 µm in depth. Mice were i.v. injected with 70kDa-Dextran-FITC (ch2 (1300 nm, 3P), ch1 (1650 nm, 4P)) to monitor blood flow as a marker of kidney health throughout the experiment.*

***Movie S1: Harmonics as a marker for non-linear toxic effects in the live kidney.*** *For pre-defined and indicated average power under the objective, time series of a superficial FOV are displayed (5-frames pre- laser exposure, 5-frames of indicated laser exposure, and 5-frames post- laser exposure) in consecutive order. Excitation wavelength of 1300 nm was used for all experiments, and images of pre- and post- laser exposure were generated using 1.97 mW average power under the objective. ch1 (cyan, THG), ch4 (magenta, SHG + albumin-AF594). Corresponding line plots from Figure S1 are depicted. All FOV were 281*281 pixel (141,62*141,62 µm).*

***Movie S2: Non-linear toxicity limit calibration in the live kidney (1300/1650 nm).*** *For pre-defined and indicated excitation wavelength and average power under the objective, time series are displayed of 104-frames of indicated laser exposure of a superficial FOV. (ch1 (cyan, THG), ch4 (magenta, SHG + albumin-AF594)). All FOV were 281*281 pixel (141,62*141,62 µm).*

***Movie S3: Z-stack fly-through of label-free imaging of the live kidney (1300/1650 nm).*** *Composite XY images of all 6 recorded channels are displayed as a fly-through with increasing z-depth (2.5 µm z-step size) for both 1300 and 1650 nm excitation. A multi-point exponential power-increase was used in depth of 2.9-36 mW for 1300 nm and 14-111 mW for 1650 nm. All XY images had a FOV of 340x340 µm, and were 200 pixel background corrected. Mouse was i.v. injected with 70kDa-Dextran-FITC (ch2 (1300 nm, 3P), ch1 (1650 nm, 4P)) to monitor blood flow as a marker of kidney health throughout the experiment.*

***Movie S4: 3D renders of label-free imaging of the live kidney (1300/1650 nm).*** *Recorded 360 degree rotation of 3D renders of label-free imaged z-stacks as depicted in Figure 3C.*

***Movie S5: Albumin leakage after glomerular damage imaged 123 µm below kidney surface.*** *Composite XY and XZ plots of the kidney show the 3D location of a glomerulus. Rolling 10-frame average images in time lapse before and after application of laser damage specifically in the glomerulus. DCT-tdTom mouse was i.v. injected with Albumin-AF680. Ch1 (yellow, autofluorescence), ch2 (cyan, THG), ch4 (gray, tdTomato), ch5 (red, albumin-AF680).*
